# Goal-directed learning is hemispherically segregated in the dorsal striatum

**DOI:** 10.64898/2026.11.30.770394

**Authors:** Genevra Hart, Thomas J. Burton, Christopher Nolan, Elahe Khosrowabadi, Jesus Bertran-Gonzalez, Bernard Balleine

## Abstract

Associative learning circuits are generally assumed to be organised bilaterally, whereas sensory inputs and motor outputs are strongly lateralised. Therefore, how associative learning is aligned with this sensorimotor organisation remains unclear. Here, we show that direct-pathway projection neurons within the posterior dorsomedial striatum and their dopaminergic inputs are required to learn goal-directed action–outcome relationships for contralateral actions, but not for ipsilateral actions. We further show that contralateral action–outcome associations encoded by these neurons regulate the long-term adaptation of dopamine reward-prediction-error signals. Together, these findings point to a reciprocal interaction: action-related dopamine signals shape striatal plasticity for encoding contralateral action–outcome associations, while those associations, in turn, guide the long-term adjustment of dopamine learning signals across the brain. This reveals the sensorimotor-dependent hemispheric organisation of goal-directed learning in the striatum.

---

In contrast to the strong hemispheric lateralisation of sensory inputs and motor outputs, the neural circuits supporting goal-directed learning are assumed to be organised bilaterally, such that unilateral disruption of a learning-related structure can leave goal-directed behaviour largely intact ^1,2,3,4,5^.

A longstanding question in neuroscience is therefore how bilaterally organised learning signals are integrated with lateralised sensorimotor systems: specifically, how goal-directed learning is routed to control contralateral motor output, and how contralaterally dominant sensory and motor signals are integrated into the formation of centralised action-outcome representations.

Goal-directed learning depends on a cortico–striatal circuit ^1,2^ centred on direct-pathway spiny projection neurons (dSPNs) in the posterior dorsomedial striatum (pDMS) ^6,7,8^. These neurons integrate glutamatergic inputs from cortical, thalamic and limbic regions, enabling cognitive, motivational and sensory features of actions and rewards to be incorporated into the specific action–outcome associations that flexibly guide decision-making according to reward value ^9,10^. In this context, dopamine release enables activity-dependent long-term plasticity at corticostriatal synapses onto dSPNs ^11^.

Several lines of evidence suggest that dopaminergic learning signals in the dorsal striatum that accompany specific actions are dominant in the hemisphere contralateral to the direction of movement ^12,13,14,15^. By contrast, reward-driven dopamine signals, which accompany reward consumption, are conveyed bilaterally and are markedly less sensitive to movement direction ^13,14^. Therefore, there remains a significant gap in our understanding of how lateralised, action-specific dopamine signals interact with bilateral reward-prediction-error signals to support goal-directed, reward-driven action–outcome learning.

We hypothesised that contralateral action-related dopamine release in the dorsomedial striatum broadcasts an action-specific reward prediction error to enable contralateral action-outcome encoding in dSPNs.

## Action-related dopamine signals become progressively lateralised across learning

To investigate this hypothesis, we first evaluated the pattern of dopamine release in the posterior dorsomedial striatum (pDMS) as rats learned an instrumental task in which spatially segregated left and right lever-press responses produced distinct rewards delivered into a central magazine (**Fig. 1A**). Using fibre photometry with the dopamine biosensor dLight1.1 ^16^ (**Fig. 1B–C, S2A)**, we recorded dopamine release bilaterally as animals acquired two novel action-outcome associations. Rats were initially trained under continuous reinforcement, with every lever press earning a reward, until they reached the criterion of 30 deliveries of each reward per day across 3 consecutive days, resulting in a minimum of 90 presses/rewards on each lever. During this training, inter-press intervals decreased rapidly before stabilising (**Fig. 1D**). We applied multiple regressions to the dopamine z-scored ΔF/F waveforms (**Fig. S1A-B**), with a separate set of events generated for each block of 30 press-reward pairings to isolate neural activity associated with the lever pressing and magazine entry. In the hemisphere ipsilateral to the lever, a small dopamine transient occurred 0.3–0.5 s after the press, temporally aligning with lever release (**Fig. 1E, left**). During the subsequent magazine entry to collect reward (**Fig. 1E, right**), dopamine release was robust but progressively diminished over blocks of trials (1-30 vs 60-90: 95% bootstrapped confidence interval (bCI)^17^ p < 0.05). In the hemisphere contralateral to the lever (**Fig. 1F**), dopamine release at the time of the press increased as training progressed (**Fig. 1F, left**; 1-30 vs. 60-90: 95% bCI p < 0.05). Reward retrieval was accompanied by a large dopamine signal (**Fig. 1F, right**), which declined significantly across trials (1-30 vs 60-90: 95% bCI p < 0.05). We assessed covariation of dopamine release between hemispheres; during presses, dopamine release was significantly positively associated between hemispheres across all training blocks, however, the slope of this relationship was reduced in the third block compared with the second (p < 0.0003, **Fig. 1G**), accompanied by an upward shift in the y-intercept, reflecting greater overall dopamine release in the contralateral hemisphere across training. In contrast, during rewarded magazine entries, dopamine release was positively associated between hemispheres to a similar extent across all training blocks (**Fig. 1H**).

**Fig. 1.**
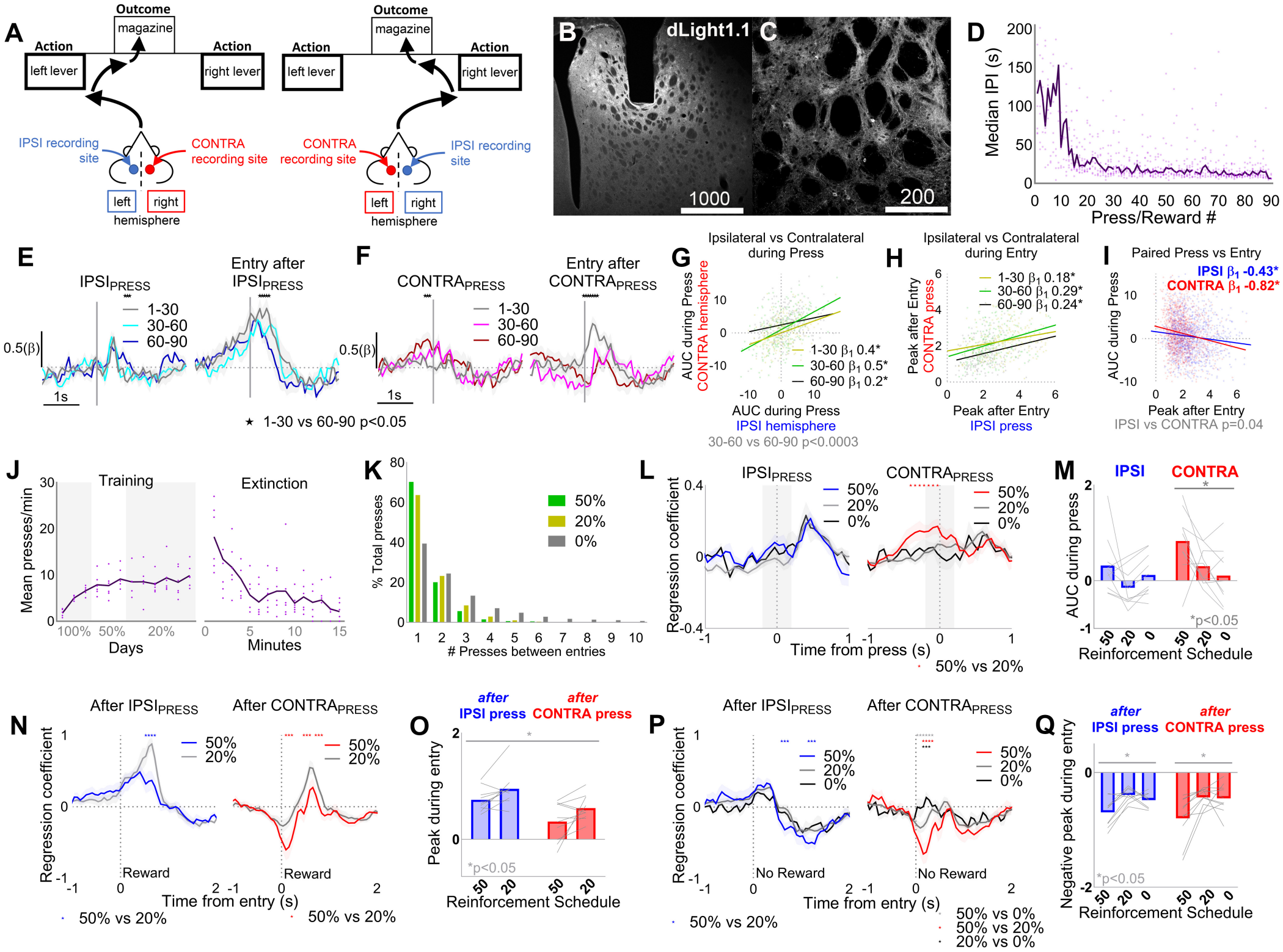
Action-related dopamine signals become lateralised and reflect reward probability. (**A**) Schematic of the training design. (**B**) Location of fibre cannula and expression of dLight1.1 in the pDMS (0.1 mm posterior to bregma). (**C**) From the same slice, dLight1.1 expression in the pDMS. (**D**) Inter-press interval (s) between all presses for all subjects across the first 90 press-reward pairings, line represents median, 54 data points are above the y-axis limit. (**E**) Subject-averaged regressed dopamine signals across blocks of 30 press-reward pairs during 100% reinforcement aligned to lever depression for ipsilateral presses (left) and the subsequent magazine entry (right), dotted line represents *β*=0, stars indicate significant differences between waveforms (95% bCI). (**F**) As in (**E**) for contralateral lever presses (left) and subsequent rewarded entries (right). (**G**) Area under the curve of z-scored ΔF/F signals aligned to lever presses, measured simultaneously in the ipsilateral and contralateral hemispheres of rats with bilateral recordings, grouped by blocks of 30 press–reward pairs. Each dot represents one press. Lines show simple linear regression fits. (**H**) As in (**G**) for peak ΔF/F signals following rewarded magazine entries. (**I**) AUC during each lever press plotted against peak during the subsequent rewarded entry for all ipsilateral and all contralateral presses. (**J**) Presses per minute averaged across days (Training-left) and each minute (Extinction-right). Line represents mean. (**K**) Number of presses between magazine entries across 50%, 20% and 0% reinforcement schedules, represented as the % of total presses. (**L**) Regressed dopamine signals during ipsilateral (left) and contralateral (right) presses, averaged across each recording site, aligned to press (dotted line). Shaded area indicates AUC window. Stars indicate significant waveform difference (95% bCI). (**M**) AUC of the regressed dopamine signal in (**L**) during the press for each recording site. Bars represent mean. (**N**) Mean regressed dopamine signals of all recording sites during rewarded magazine entries after ipsilateral (left) or contralateral (right) presses, aligned to the time of entry (dotted line). Stars indicate significant waveform differences (95% bCI). (**O**) Peak of the regressed dopamine signal in (**N**) for each recording site during rewarded magazine entries after an IPSI or CONTRA press. Bars represent mean of all recording sites. (**P**) As in (**N**), for nonrewarded magazine entries. (**Q**) Negative peak regressed dopamine following a nonrewarded magazine entry for each recording site. Bars represent mean.

We hypothesised that this developing hemispheric lateralisation of action-related dopamine release reflected reward prediction during reward-associated lever presses, reducing the prediction error, and consequently the dopamine response, at the time of reward delivery. To test this possibility, we assessed whether dopamine release during the action was related to release during the immediately subsequent magazine entry. If these signals reflect distinct processes (e.g., movement or action prediction error vs. reward prediction error), little relationship would be expected between them. In both hemispheres, however, we observed a significant negative relationship: the larger the dopamine response during the action, the smaller the dopamine response during reward retrieval (**Fig. 1I**). This relationship was significantly stronger in the hemisphere contralateral to the lever press (p = 0.04) suggesting that at least some of the variance in these signals reflects a common underlying mechanism, and that this mechanism is contralaterally dominant.

## Action-specific dopamine activity reflects reward probability rather than vigour

To assess divergent predictions from response-vigour versus prediction-error accounts of dopamine release, we progressively reduced the probability of reward from 100% to 50% to 20% and finally extinction (0%). A response vigour account of contralateral action-related dopamine release anticipates more dopamine with greater response vigour, whereas a reward-prediction-error account predicts a reduction in action-related dopamine release as reward probability declines, provided predictions are updated on a press-by-press basis rather than across sequences. Press rates steadily increased as reward probability decreased (**Fig. 1J, left;** significant linear trend; F(1,5) = 24.2, p = 0.004), and decreased across the final day of extinction (**Fig. 1J, right;** F(1,5) = 21.6, p = 0.006). Because reward delivery was apparently undetected (**Fig. S1C**), animals continued to check the magazine frequently, generally after every 1-2 presses (**Fig. 1K**), confirming the absence of extended press sequences. Regressed dopamine signals aligned to lever presses in the ipsilateral hemisphere did not differ significantly across training schedules (**Fig. 1L, left**), however, contralateral press-aligned signals diminished across training, with greater dopamine release during presses rewarded at 50% than 20% probability (**Fig. 1L, right**; 95% bCI, p < 0.05), a pattern corroborated by the area under the curve (AUC) analysis (**Fig. 1M**: IPSI F values < 1.0; CONTRA 50% vs 20% F(1,9)=5.4, p = 0.045; CONTRA 50% vs 0% F(1,9)=7.6, p = 0.006). Consistent with initial training, dopamine release was greater overall in the contralateral hemisphere (**Fig. 2M**; main effect of hemisphere, F(1,9)=5.5, p = 0.04).

**Fig. 2.**
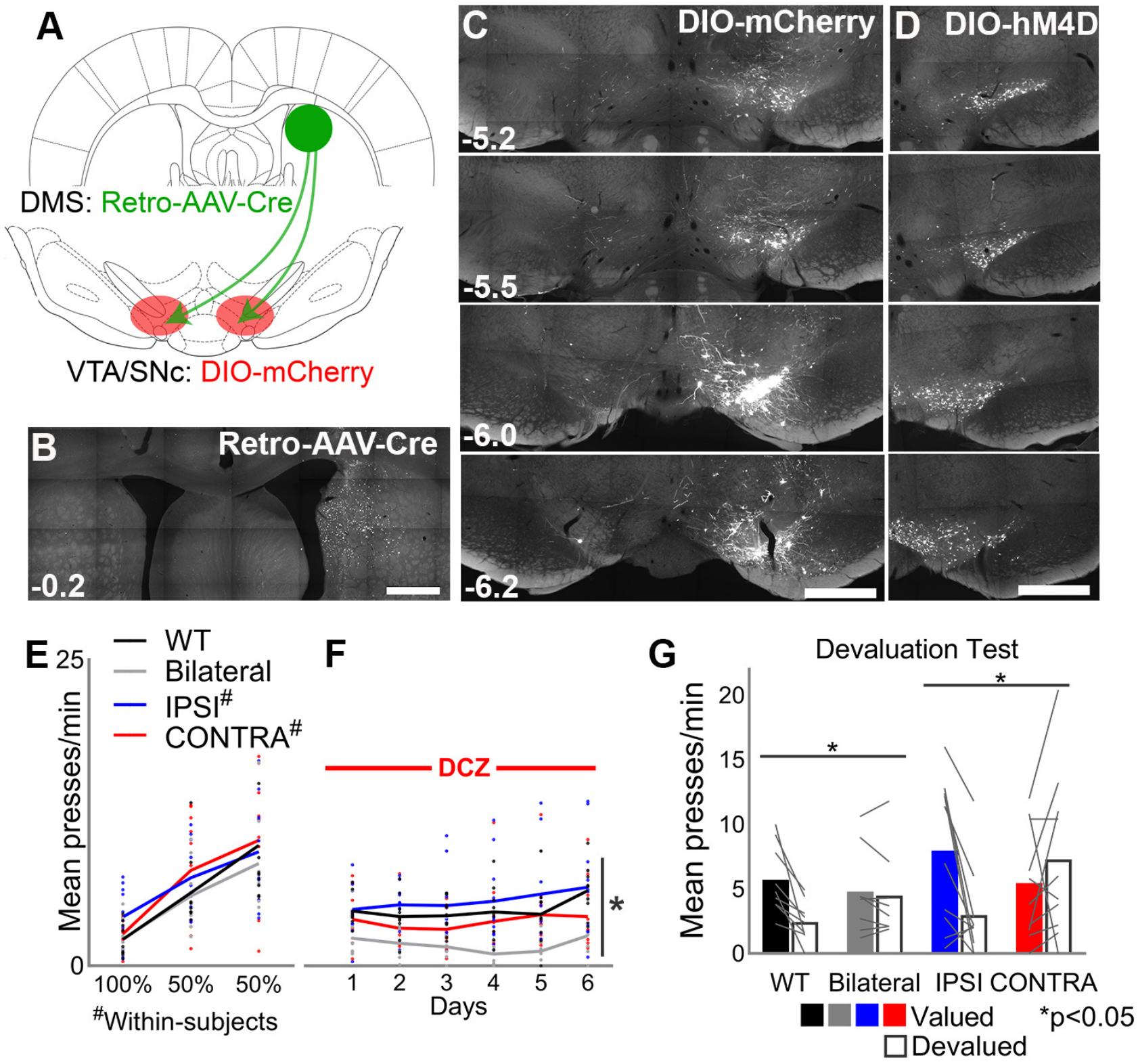
Action-reward learning is mediated by hemispherically segregated dopaminergic pathways. (**A**) Schematic of the viral injections for tracing. (**B**) Expression of unilateral retrograde AAV-Cre in pDMS 0.2 mm posterior to bregma, scale bar=1000*µ*m. (**C**) Bilateral expression of DIO mCherry in the VTA/SNc, numbers indicate A/P co-ordinates (mm from bregma), scale bar=1000*µ*m. (**D**) Expression of DIO-hM4D in one example rat from the data at matched A/P co-ordinates to (**C**), scale bar=1000*µ*m. (**E**) Mean presses per minute for each rat averaged across each day of pre-training and (**F**) training under DCZ; group means represented by lines. (**G**) Mean presses per minute for each rat on the valued and devalued lever averaged across each test day, bars represent group means.

Dopamine signals during rewarded magazine entries (**Fig. 1N-O**) scaled with reward probability, with greater dopamine release for rarer rewards delivered at 20% than 50% probability (**Fig. 1N**: 95% bCI, p < 0.05; **Fig. 1O:** 20% vs 50% F(1,9) =6.4, p = 0.03). We observed greater peak release during entries that followed ipsilateral than contralateral presses (**Fig. 1O**, main effect of hemisphere, F(1,9) =12.9, p = 0.006), likely reflecting differences in the preceding movement direction (i.e., contralateral approach following ipsilateral lever presses). During unrewarded magazine entries after a press, regressed dopamine waveforms revealed a negative RPE-like signal following contralateral lever presses (**Fig. 1P, right**; 95% bCI, p < 0.05) that was less robust ipsilaterally (**Fig. 1P, left**). However, in both hemispheres there was a greater dopamine dip under the 50% schedule than under either the 20% schedule or extinction (**Fig. 1Q**: IPSI 50% vs 20% F(1,9) =25.4, p=0.001; IPSI 50% vs 0% F(1,9) =7.6, p = 0.02; CONTRA 50% vs 20% F(1,9) =15.0, p=0.004; CONTRA 50% vs 0% F(1,9) =5.2, p = 0.049). These findings are consistent with a bilateral RPE-like dopamine signal at the time of rewarded and unrewarded magazine entries (see also **Fig. S1D-F** z-scored ΔF/F signals which conform to this pattern).

## Action-reward learning is mediated by hemispherically segregated dopaminergic pathways

We next sought to test whether dopamine neurons in each hemisphere differentially contribute to learning ipsilateral vs. contralateral action–outcome associations. We first mapped the distribution of nigral and VTA neurons projecting to the ipsilateral and contralateral pDMS by injecting a retrogradely transported AAV-Cre unilaterally into the pDMS and bilaterally injecting a Cre-dependent fluorophore (DIO-mCherry) into the VTA/medial SNc of wild-type rats (**Fig. 2A–B**). We observed dense ipsilateral projections to the pDMS arising from the lateral VTA/medial SNc, but very few contralateral projections (**Fig. 2C**), confirming that dopamine innervation of the pDMS is predominantly ipsilateral.

To selectively silence these neurons during training, we injected a Cre-dependent inhibitory DREADD (DIO-hM4D) unilaterally into the lateral VTA/medial SNc of TH-Cre rats (**Fig. 2D, S2B**), allowing us to compare the effect of unilaterally reduced dopamine activity on learning the contralateral action-outcome association against learning the ipsilateral action-outcome association. We used two other groups as controls: a group of TH-Cre rats given bilateral DIO-hM4D (Bilateral), serving as a negative control, and a group of wild-type littermates (WT), which received bilateral DIO-hM4D injections and served as a positive control.

After pre-training instrumental responses with grain pellets (**Fig. 2E**), rats were trained on two levers delivering distinct liquid outcomes at a 50% probability (**Fig. 2F**). Responding during this two-lever discrimination training was generally lower than during pre-training, because liquid rewards take longer to consume. Systemic deschloroclozapine (DCZ) was administered before each session to selectively silence DIO-hM4D-expressing dopamine neurons throughout training. Responding in the unilateral group was numerically higher on the IPSI than the CONTRA lever (F(1,24) = 4.1, p = 0.054) but both levers were similar to WT controls (Fs < 1.5) whereas, unsurprisingly, Group Bilateral pressed at a significantly lower rate than both other groups (F(1,24): Bilateral vs WT F = 11.56, p =0.002, Bilateral vs IPSI F=13.6, p =0.001; Bilateral vs CONTRA F=5.4, p = 0.03).

To determine whether rats acquired the specific action–outcome associations during training, we conducted outcome devaluation tests using specific satiety^1,2,4,6,13,18,19^ (**Fig. 2G**). Press rates for Groups WT and Bilateral were averaged across left and right levers, whereas press rates for Group Unilateral are shown separately for the IPSI and CONTRA levers. There were no significant differences between groups in overall response rates, averaged across levers (Fs < 2.0). There was a significant group *×* devaluation interaction between the WT and Bilateral groups (F(1,24) = 9.1, p =0.006), confirming that the devaluation effect was significantly attenuated by bilateral TH-neuron inhibition. A similar effect was observed within subjects in Group Unilateral: Overall response rates did not differ between the IPSI and CONTRA levers (F < 1.0); however, there was a significant lever *×* devaluation interaction (F(1,24) = 4.3, p < 0.05), confirming a significantly larger devaluation effect on the IPSI lever than the CONTRA lever.

We separately compared the magnitude of devaluation on the IPSI and CONTRA levers with that observed in the WT and Bilateral groups. The magnitude of devaluation on the IPSI lever did not differ significantly from WT controls (Bonferroni (k=2), F(1,24) = 1.2), but was significantly greater than that observed in the Bilateral group (IPSI vs Bilateral group x devaluation interaction Bonferroni (k=2) F(1,24) = 8.4, F_c_=5.7). The opposite pattern was observed for the CONTRA lever: the devaluation effect was significantly attenuated relative to WT controls (CONTRA vs WT group x devaluation interaction Bonferroni (k=2), F(1,24) = 8.3, F_c_=5.7), but did not significantly differ from the Bilateral group (F(1,24) = 1.4). Therefore, we found that unilateral dopamine neuron inhibition selectively impaired learning the contralateral action–outcome association, providing functional evidence that dopamine neurons in each hemisphere preferentially contribute to encoding contralateral action–outcome associations.

## Coordinated dopamine release and dSPN activity emerge during learning

We next characterized calcium activity bilaterally in dSPNs in an identical task by expressing the Cre-dependent calcium indicator GCaMP8f in dSPNs of DRD1-Cre rats (**Fig. S2A, S3A**). Across the first 90 press-reward pairings (**Fig. 3A**), calcium activity in dSPNs was only minimally modulated around the time of the lever press (**Fig. 3B-C, left**) whereas rewarded magazine entries elicited robust dSPN activity in both hemispheres (**Fig. 3B-C, right**) followed by a pronounced dip. Across initial training, this reward-related waveform shifted downward, resulting in a significant deepening of the post-entry dip following ipsilateral presses (**Fig. 3B, right**) and a reduction in the peak calcium response following contralateral presses (**Fig. 3C, right**). We calculated the AUC of the z-scored ΔF/F signals during each press (**Fig. S3B-C**), and assessed covariation of dopamine release between hemispheres. Calcium activity was initially unsynchronised between hemispheres during both presses and rewards (**Fig. S3D-E**), though synchrony emerged across blocks of training **(Fig. S3D-E**, p values < 0.03). We assessed the relationship between activity during the lever press and the subsequent rewarded magazine entry within each hemisphere (**Fig. 3D**). Similarly to dopamine release, there was a significant negative relationship between dSPN activity at the time of the press and activity during reward retrieval in both hemispheres; the difference between these slopes did not reach significance (p=0.06).

**Fig. 3.**
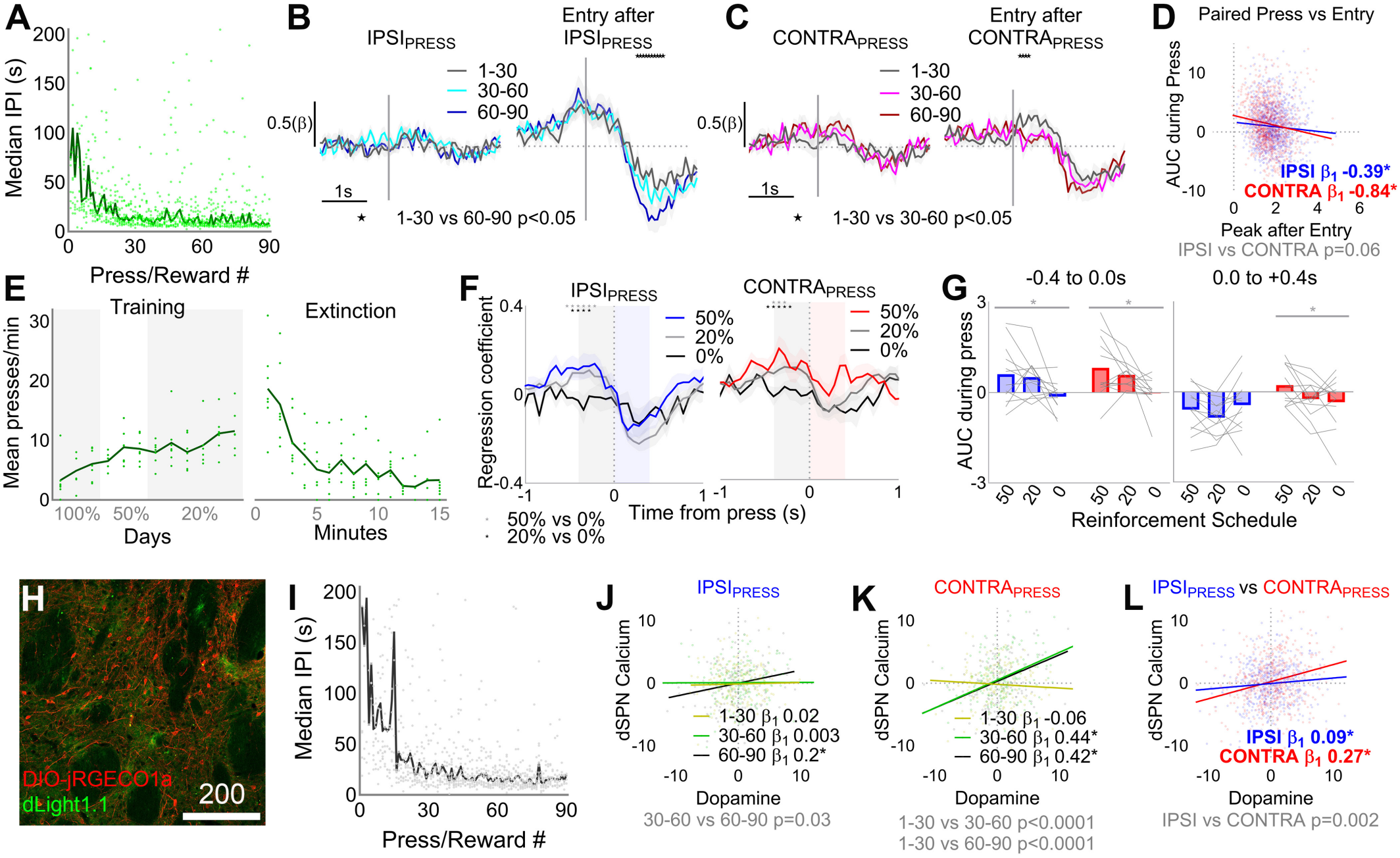
Contralateral actions are represented in dSPN activity during lever presses. (**A**) Inter-press interval (s) for the first 90 presses/rewards for each lever for each animal. Line represents median, 73 data points are above y-axis limits. (**B**) Regressed calcium signals averaged across recording sites within blocks of 30 press-reward pairs during 100% reinforcement training aligned to lever depression for ipsilateral presses (left) and the subsequent magazine entry (right), dotted line represents *β*=0, stars indicate significant differences between waveforms (95% bCI). (**C**) As in (**B**) for contralateral lever presses (left) and subsequent rewarded entries (right). (**D**) AUC during ipsilateral and contralateral lever presses plotted against the peak calcium signal during the immediately following rewarded entry for the first 90 press-reward pairs for all rats. Each dot represents one press. Lines show simple linear regression fits. (**E**) Presses per minute averaged across training days (left) and each minute of extinction (right), line represents mean. (**F**) Regressed calcium signals averaged across recording sites during ipsilateral (left) and contralateral (right) presses, aligned to press (dotted line). Shaded areas indicate AUC windows. Stars indicate significant difference (95% bCI). (**G**) AUC of the regressed calcium signal in (**F**) during press for each recording site. Bars represent means. (**H**) Co-expression of dLight (green) and jRGECO1a in dSPNs (red) in the pDMS in a representative rat. (**I**) Inter-press interval (s) for the first 90 presses/rewards for each lever for each animal, line represents median, 86 data points are above y-axis limits. (**J-K**) Area under the curve (AUC) of the z-scored ΔF/F dopamine and calcium signal for each ipsilateral (**J**) and contralateral (**K**) lever press, subdivided into blocks of 30 presses during 100% reinforcement. Lines show simple linear regression fits. (**L**) As in (**J-K**) for all 90 ipsilateral and contralateral presses.

Rats underwent an additional 10 days of training with decreasing reward probability. Press rates increased across days of rewarded training (**Fig. 3E, left;** significant linear trend; F(1,6)=12.0, p = 0.01), and decreased across minutes during extinction (**Fig. 3E, right;** significant linear trend; F(1,6)=32, p < 0.001). Calcium activity in dSPNs during lever presses (**Fig. 3F)** followed a biphasic profile aligned to the press, increasing across the 1 s preceding the press followed by a sharp reduction at the time of lever depression. This pre-press elevation was present in both hemispheres under the 50% and 20% reward schedules but was abolished during extinction (**Fig. 3F**: 95% bCI, 20% and 50% vs 0%, p < 0.05). We separated the AUC analysis into two windows: a pre-press epoch (*−*0.4 s to 0 s) and a peri-press epoch (0 s to +0.4 s relative to lever depression; **Fig. 3F**, left and right shaded regions). As indicated in the waveforms, when examining AUC during the pre-press epoch (**Fig. 3G, left**), calcium activity did not differ between hemispheres (F<1.5). However, both hemispheres showed elevated activity in rewarded vs unrewarded sessions (F(1,11) tests: 50% vs 0% reward, IPSI=6.4, p = 0.03, and CONTRA= 4.9, p = 0.049; 20% vs 0%, IPSI= 6.8, p = 0.02, and CONTRA= 7.9, p = 0.02). There was no difference between 50% and 20% schedules in either hemisphere (both F < 1), indicating that this activity reflected reward availability rather than probability.

In the peri-press window (**Fig. 3G, right**), ipsilateral dSPNs showed an overall inhibition of activity relative to contralateral dSPNs (main effect of hemisphere F(1,11) =8.2, p = 0.02), and there was no difference in calcium signals in the ipsilateral hemisphere across reward probabilities (F’s < 1). By contrast, there was a significant linear relationship between contralateral dSPN activity and reward probability (CONTRA 50% vs 20% F(1,11) =5.5, p = 0.04; 50% vs 0%: F(1,11) =6.3, p = 0.03; see also **Fig. S3M** for corresponding ΔF/F signals). During magazine entries, dSPN activity was greater on rewarded vs unrewarded entries, however, unlike dopamine release, signals only weakly scaled according to RPEs (**Fig. S3I-L, S3N-O**).

We hypothesised that dopamine release drives plasticity that progressively shapes and coordinates dSPN activity across learning. To investigate this relationship, we trained a separate cohort of DRD1-Cre rats, which co-expressed dLight1.1 and Cre-dependent jRGECO1a in the pDMS (**Fig. 3H, S2A**).

We trained rats for three days with 100% reward probability (**Fig. 3I**). There was no significant relationship between dopamine release and dSPN activity during the lever press across the first 30 press-reward pairings in either hemisphere (**Fig. 3J-K**). In the ipsilateral hemisphere (**Fig. 3J**), this signalling remained uncorrelated across the next 30 press-reward pairings, with a significant positive relationship only emerging in the final training block (30-60 vs 60-90 p = 0.03). During contralateral lever presses (**Fig. 3K**), this relationship emerged earlier in training, indicated by a significant increase in slope from trials 1-30 to 30-60 and 60-90 (both p < 0.0001). To directly compare the relationship between dopamine release and dSPN activity during ipsilateral and contralateral actions, we pooled data across the first 90 lever presses (**Fig. 3L**). There was a significant positive relationship between dopamine release and dSPN activity during both ipsilateral and contralateral presses. However, this relationship was significantly stronger for contralateral presses (IPSI vs CONTRA, p=0.002, **Fig. 3L**). Therefore, dopamine release and dSPN activity are initially uncoupled during actions early in instrumental learning but become progressively correlated across training. This coupling developed more rapidly in the hemisphere contralateral to the action. By contrast, dopamine release and dSPN activity were highly correlated across both hemispheres during reward retrieval even at the earliest stages of training (**Fig. S3F-H**).

## Action-outcome associations are encoded in hemispherically segregated populations of dSPNs

A primary mechanism through which striatal dopamine modulates corticostriatal plasticity is activation of D1 receptors on dSPNs, which stimulates the cyclic adenosine monophosphate-protein kinase A (cAMP-PKA) pathway. To investigate the contribution of D1-mediated dSPN signalling to the acquisition of action–reward associations, we expressed the inhibitory DREADD hM4Di unilaterally in dSPNs of transgenic DRD1-Cre rats with the control fluorophore mCherry expressed in the other hemisphere (**Fig. S2C-D**). We simultaneously recorded pDMS dopamine release as an online neural readout of reward prediction error. Each lever was classified according to whether it was ipsilateral or contralateral to the inactivated hemisphere: hM4D-IPSI (blue) and hM4D-CONTRA (red) (**Fig. 4A**) with rewards classified according to the lever press that earned them.

**Fig. 4.**
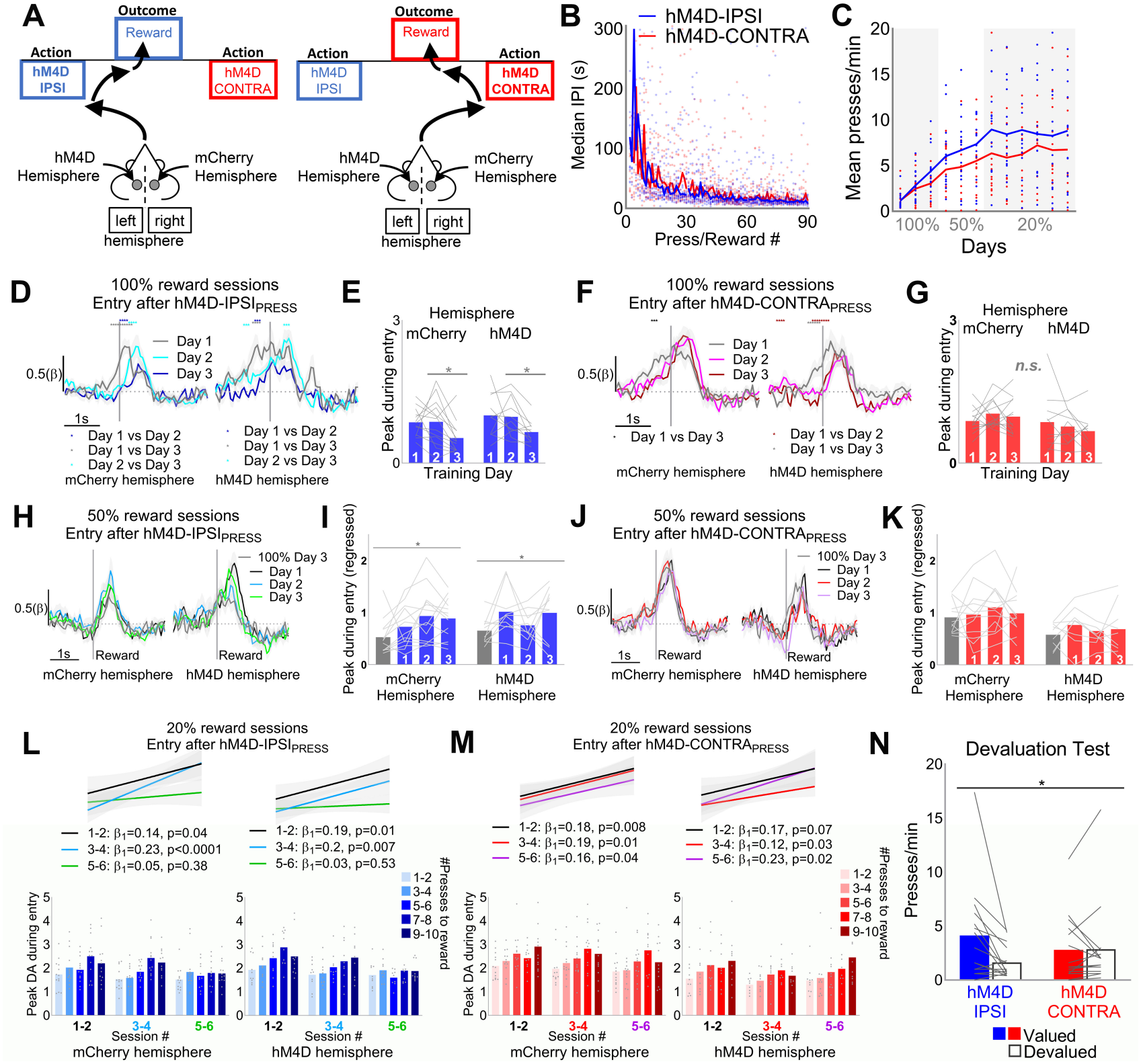
Distinct action-reward associations are encoded in hemispherically segregated populations of dSPNs. (**A**) Schematic of the training design. (**B**) Inter-press interval (s) for the first 90 presses/rewards for each lever for each animal, lines represent median, 154 data points are above y-axis limits. (**C**) Presses per minute averaged across days of training on the hM4D-IPSI (blue) and the hM4D-CONTRA (red) levers, line represents mean. (**D**) Subject-averaged regressed dopamine signals across each day of 100% training aligned to rewarded magazine entry after an hM4D-IPSI lever press. Left and right plots show signals in the intact (mCherry) and hM4D inhibited hemispheres, respectively. Dotted line represents *β*=0, stars indicate significant waveform differences (95% bCI). (**E**) Peak of the regressed dopamine signal in (**D**) for each subject/recording site across each day of 100% training. Bars represent means. (**F-G**) As in (**D-E**) for rewarded entries after an hM4D-CONTRA press. (**H-K**) As in (**D-G**) for rewarded entries across each day of 50% training, and day 3 of 100% training. (**L**) Bottom: Subject-averaged peak ΔF/F dopamine signal during rewarded entries after an hM4D-IPSI press, grouped according to the number of presses since last reward (1-10) averaged across sessions 1-2, 3-4 and 5-6. Individual data points show average for each subject/recording site, bars represent means. Top: Line fits of simple linear regressions of data shown below; number of presses to reward (x) against peak dopamine during entry (y). Left: signals in the intact (mCherry) hemisphere, Right: signals in the hM4D inhibited hemisphere. (**M**) As in (**L**), for rewarded entries that occurred after an hM4D-CONTRA press. (**N**) Mean presses per minute for each rat on the hM4D-IPSI and hM4D-CONTRA levers when they were valued and devalued, bars represent group means.

Rats were first trained drug-free to a criterion of 30 rewards earned in a single session (Day 1), establishing baseline dopamine responses. From Day 2 onwards, rats received daily DCZ injections. There were no differences in press rates on the two levers at a 100% reward probability (**Fig. 4B**, F’s<2.5), however, as response rate increased over training, there was numerically lower responding on the hM4D-CONTRA lever relative to the hM4D-IPSI lever (**Fig. 4C**, F(1,14)=2.3, p=0.15). Press rates increased across training days on both levers (**Fig. 4C**, linear trend, F(1,14)=29.9, p < 0.001), with no interaction in the rate of this increase (F<1.0).

Across the first three days of 100% training, reward-related dopamine release in both hemispheres decreased for rewards earned by the hM4D-IPSI lever, consistent with rats learning to predict the reward. There was a significant reduction in dopamine release from Day 2 to Day 3 of training (**Fig. 4D**, Day 2 vs Day 3 95% bCI; **Fig. 4E**, mCherry hemisphere F(1,12) = 8.1, p = 0.02 and hM4D hemisphere F(1,9) = 8.5, p = 0.02). By contrast, the magnitude of dopamine release remained stable across training days for rewards earned by the hM4D-CONTRA lever (**Fig. 4F-G**). Regressed waveforms showed some differences between Day 1 (drug-free) and Days 2–3 (**Fig. 4F**, 95% bCI, p < 0.05); however, these differences primarily reflected a temporal shift in the dopamine peak, as animals began entering the magazine sooner relative to the reward delivery. Importantly, dopamine responses did not differ between Day 2 and Day 3 in *either hemisphere*. This stability was also evident in the mean peak dopamine responses (**Fig. 4G**), with no significant differences between training days in either the mCherry hemisphere (Fs(1,12) < 2.0, ps > 0.18) or hM4D hemisphere (Fs(1,9) < 1.0).

During lever presses, regressed dopamine signals showed little change across the first 3 training days on either lever (**Fig. S4A-D**). However, the AUC of the regressed signal revealed a contralateral bias in dopamine signalling in the mCherry hemisphere (hM4D-IPSI vs hM4D-CONTRA lever, F(1,12)=12.1, p = 0.005, **Fig. S4B**), indicating that dopamine signalling in the intact hemisphere was sensitive to the direction of the action. This bias was absent in the hM4D hemisphere during early training (F<1.0, **Fig. S4D**). However, as training progressed, this bias developed in the hM4D hemisphere and was present across training at the 50% and 20% probabilities (**Fig. S4E-H**, hM4D-IPSI vs hM4D-CONTRA lever: mCherry hemisphere F(1,12)=9.97, p=0.008, **Fig. S4F**; hM4D hemisphere, F(1,9)=24.7, p=0.001, **S4H**).

## Contralateral dSPNs are required for long-term adaptation of dopaminergic RPEs

Dopamine release during rewards earned by the hM4D-IPSI lever across the three days of 50% reinforcement training is shown in **Fig. 4H-I**, plotted relative to rewards earned on the final day of 100% training. As predicted by standard RPE models, dopamine release during rewarded magazine entries increased following the transition from 100% to 50% reward in both hemispheres (**Fig. 4I**; 100% vs 50%: mCherry hemisphere, F(1,12)=9.2, p = 0.01; hM4D hemisphere, F(1,9)=8.4, p = 0.02). In contrast, there was no change in the dopamine signalling during rewards earned by the hM4D-CONTRA lever following the transition to 50% reward (**Fig. 4J-K**; 100% vs 50% F’s < 2.0). A similar increase in dopamine signalling occurred across the transition from 50% to 20% reward earned on the hM4D-IPSI lever (**Fig. S4I-J** mCherry hemisphere (F(1,11) = 7.3, p = 0.02 and hM4D hemisphere, F(1,8) = 5.3, p = 0.05). However, although dopamine release increased numerically on the hM4D-CONTRA lever, this increase did not reach significance in either hemisphere (**Fig. S4K-L**, mCherry hemisphere, F(1,11) = 4.4, p = 0.06; hM4D hemisphere, F(1,8) = 1.7, p = 0.2).

Dopamine release during reward retrieval was sensitive to recent reward history. Across the initial days of training on 20% reward, the magnitude of dopamine release increased according to the number of presses required to earn the reward, for rewards earned by both the hM4D-IPSI and hM4D-CONTRA levers (**Fig. 4L-M, bottom**). Linear regressions of subject-averaged peak responses confirmed significant positive slopes according to the number of presses required to earn rewards during Sessions 1-2 and 3-4 in both hemispheres (**Fig. 4L-M, top**, sessions 1-2 and 3-4 p’s < 0.05), indicating that reward-related dopamine release reflected within-session changes in local RPEs, and that local dSPN inhibition did not disrupt trial-by-trial adjustment of dopaminergic reward prediction error signals. By the final two training sessions, dopamine signals for rewards earned by the hM4D-IPSI lever had adjusted to the expected reward rate, resulting in a similar magnitude of dopamine release across all press ranges, and no linear relationship between dopamine release and the number of presses required to earn rewards (**Fig. 4L, top**, Session 5-6, p values > 0.3). However, this long-term adaptation failed to occur for rewards earned by the hM4D-CONTRA lever; dopamine release continued to increase significantly with the number of presses required to earn the reward even during the final two sessions (**Fig. 4M, top**, session 5-6 p values < 0.05).

These adaptations in expected reward rate were reflected in the session-averaged regressed dopamine signals (**Fig. S4I-L**), which significantly diminished across sessions for rewards earned by the hM4D-IPSI lever (linear trend, **Fig. S4J** mCherry hemisphere, Bonferroni (k=2), F(1,11) = 14.05, F_c_=6.7; hM4D hemisphere, Bonferroni (k=2), F(1,8) = 18.3, F_c_=7.6). There was no evidence that regressed dopamine signals during unrewarded magazine entries changed across training sessions for either reward in either hemisphere (**Fig. S4M-N**) although, as empty magazine entries occurred after every 1-2 presses, fluctuations in negative RPEs according to recent reward (or nonreward) were less easily detected.

We used DeepLabCut to compare broad movement trajectories associated with pressing the hM4D-IPSI and hM4D-CONTRA lever for each animal on the first and final days of 20% reward training. Across the 2-s peri-press window, rats showed comparable speed upon approach and withdrawal from the lever on both days (**Fig. S4O**, IPSI vs CONTRA 95% bCI non-sig). We analysed within-subject variability in spatial trajectory upon approach and withdrawal from the lever (**Fig. S4P**); there was no main effect of day or lever (F’s < 1.5) but there was a significant main effect of epoch (Before vs After press), with a significantly lower correlation between trajectories in the post-press window compared to the pre-press window (F(1,20)=74.64, p < 0.001), likely because some, but not all, presses were followed by a magazine entry. Critically, there was no interaction between this effect and either training day or lever (Fs < 2.5), indicating that variability in movement trajectory was relatively stable across training days and levers. Together, these results show that, although within-session adjustments in reward expectation persist independently of dopamine-induced dSPN plasticity, the long-term plasticity of dSPNs was required to convert these transient signals into stable learning across days. To directly test this conclusion, after the final day of training we tested rats for goal-directed responding on each lever using an outcome devaluation test, conducted drug-free (**Fig. 4N**). There was no overall difference in response rates on the two levers (F<1.0). However, responding on the hM4D-IPSI lever was more sensitive to reward value than responding on the hM4D-CONTRA lever (lever *×* devaluation interaction F(1,14)=4.6, p = 0.05). Therefore, preventing dopamine-mediated plasticity unilaterally in dSPNs produced a selective impairment in retaining learning about the contralateral action-outcome association.

## Discussion

Here, we have identified a functional circuit by which long-term relationships between actions and their consequences are encoded within contralaterally dominant dorsal striatal dSPN populations during the acquisition of goal-directed action. By studying spatially distinct actions, we isolated hemispherically segregated functional circuits required for learning each action-outcome association, which involved interacting activity between dopamine neurons and dSPNs in the hemisphere contralateral to the corresponding action.

Despite substantial evidence that the pDMS is critical for action-reward learning ^1,2,5,6,7,8,18,19^, numerous studies from our lab and others have, until now, failed to recognise the specificity of this learning to the particular action–outcome association encoded within each hemisphere (but see ^2^, which showed a partial impairment after unilateral inactivation). As previously reported ^12,13,15,20^, we show that dopaminergic signals were contralaterally dominant during action execution. Although action-related dopamine signals were substantially smaller than reward-related signals, we replicated previous evidence that they scaled with reward prediction, determined by the rate of reward ^12,13^. However, in contrast to these reports, we found this scaling was not evident in ipsilateral action-related signals, with the critical difference likely being our elimination of Pavlovian cues signalling reward delivery. We additionally found that, across the earliest stages of learning, dSPN activity became increasingly related to dopamine release, with this relationship emerging earlier and more strongly in the hemisphere contralateral to the action. We propose that this asymmetry in dopamine release is the primary mechanism driving the hemispherically lateralised long-term encoding of distinct action–reward associations by dSPNs.

At the time of reward, substantially larger bilateral dopaminergic RPEs reflected recent reward history over timescales of minutes. Importantly, the minute-by-minute modulation of this error term did not require contralateral dSPN plasticity. In contrast, long-term adjustment of action-outcome associations across days critically relied on dSPN plasticity in the contralateral hemisphere, which updated bilateral dopamine neuron RPEs, presumably via the broader cortico-basal ganglia feedback circuitry including bilateral striatal inputs from prefrontal cortices ^1,2,8^. Action-outcome learning is, therefore, both bilaterally represented for ongoing adaptation and locally stored within those circuits most proximal to the control of behaviour. This system has both intuitive and counterintuitive characteristics: a substantial number of studies have found an asymmetry in dopamine ^12,13,15,21^ and dSPN activity ^22^ during lever pressing tasks similar to the one described here. As in previous studies, these actions are not exclusively lateralised motorically; animals approached the lever using both sides of their bodies and frequently used both paws to press it. It is unlikely, therefore, that the distribution of each action-reward association is represented exclusively in one hemisphere. Rather, we propose that the strength of the hemispheric bias in dSPN encoding corresponds to the strength of the asymmetry in dopamine signalling. The high degree of asymmetry in dopamine release in this task, and its functional requirement for action-outcome encoding, would therefore be expected to generate substantial hemispheric asymmetry in dSPN long-term plasticity underlying action–outcome learning in this task.

Our findings provide further evidence that hemispherically segregated dopamine release in the pDMS is critical for learning, independently of movement-related effects, and contextualise this neuromodulatory mechanism with regard to its post-synaptic targets. We showed that both dopamine neurons and dSPNs were necessary for learning the action–outcome association contralateral to the manipulated hemisphere. Disrupting the long-term storage of this association locally in contralateral dSPNs had a profound but selective effect on bilateral reward-related dopamine release; a relatively unambiguous neural measure of learning. Within training sessions, reward-prediction-error signals accompanying rewards earned by the contralateral lever continued to adjust according to recent reward history. However, these signals failed to adapt across training days. This pattern is not consistent with a purely motor account of the deficit: dSPN inhibition selectively impaired the long-term retention of the contralateral action–outcome association while leaving within-session error correction largely intact. This arrangement is consistent with the organisation of the underlying circuitry: dopamine population activity seems poorly suited to encode movement in a high-dimensional manner ^23,24^, and stimulation studies suggest that dopamine can influence the vigour of subsequent movements and, through reinforcement, reshape action use and sequence structure beyond the stimulation period ^25,26,27,28^. Therefore, dopamine signals may be better suited to representing low-dimensional information about general motor output. They could act as a gain control on broadly distributed learning signals, modulating their magnitude according to movement direction and thereby differentiating dSPN populations engaged in encoding distinct action–outcome associations. This may be particularly important in the pDMS, which receives limited direct motor input.

Finally, although we have framed these findings in terms of reward-prediction errors (RPEs), they do not commit to any particular model of how RPEs are instantiated. For example, the dopaminergic adaptation in rate estimation observed in the final experiment may be captured by several models, including model-based reinforcement learning^29^ and adjusted net contingency for causal relations (ANCCR)^30^. However, existing models provide limited insight into how long-term learning is retained or how this stored information subsequently modulates future dopamine learning signals. The present findings reveal, therefore, a fundamental organising principle of the anatomical architecture within which reward predictions are learned, retained, and subsequently updated.

## Materials and Methods

### Animals

Experiments were conducted in healthy, experimentally naïve outbred DRD1-Cre, TH-Cre or wild-type Long-Evans rats, aged 8–16 weeks (210–650 g) before surgery, obtained from Randwick Rat Breeding Facility at the University of New South Wales. Rats were housed in transparent plastic boxes in groups of 2–4 in a climate-controlled colony room and maintained on a 12 h light/dark cycle (lights on at 07:00). All experimental procedures were conducted during the light phase. Water and standard lab chow were continuously available prior to the start of the experiment. All experimental and surgical procedures were approved by the Animal Ethics Committee at the University of New South Wales and conformed to the guidelines set out by the American Psychological Association for the treatment of animals in research.

#### Exclusions

Rats were excluded from the behavioural and fibre photometry analysis if they had misplaced DREADDs expression, damage caused by infection, or both recording sites were excluded. Recording sites were excluded from the fibre photometry analysis if the fibre photometry cannula was misplaced or immunofluorescence showed no biosensor expression around the fibre tip. Fibre photometry signals were additionally parsed for inclusion based on signal quality, which was determined by the magnitude of the z-scored signal to the rewarded magazine entry averaged across Day 1 of training: Recordings that did not show at least 0.3z modulation following a rewarded magazine entry were excluded. This left each experiment with the following subject numbers:

**Fig. 1:** There were n=6 rats (4 female), 4 rats with bilateral recordings, 2 unilateral, 10 recording sites total.

**Fig. 2:** Group WT contained n=9 wild-type rats (7 female), Group Bilateral contained n=8 TH-Cre rats (5 female), and Group Unilateral contained n=10 TH-Cre rats (7 female). Tracing was conducted in n=4 wild-type rats.

**Fig. 3:** Combined dopamine and calcium recordings were obtained from six DRD1-Cre rats (three female), all with unilateral recordings (six sites total). Calcium recordings from dSPNs were obtained from seven DRD1-Cre rats (three female); five rats had bilateral recordings and two had unilateral recordings (12 sites total).

**Fig. 4:** There were n=15 DRD1-Cre rats (8 female, 6 with DREADD inhibition in the left pDMS), 8 rats with bilateral recordings, 7 unilateral, 23 recording sites total.

### Viruses

All viruses were sourced from Addgene and infused undiluted at a rate of 0.1 *µ*L per min, followed by a 2-min diffusion period. With the exception of the retrograde AAV-Cre which was infused at a volume of 0.3 *µ*L, all other viruses were infused at a total volume of 0.7 *µ*L per site.

Viruses used:

For **Fig. 1**: AAV5-CAG-dLight1.1 (111067 Titre 1.8E13)

For **Fig. 2**: pAAV5-hSyn-DIO-hM4D-mCherry (44362, Titre 2.1E13); rAAV5.CMV.HI.eGFP-CRE.WPRE.SV40 (105545 Titre 2E13); AAV5-hSyn-DIO-mCherry (50459 Titre 8.4E12)

For **Fig. 3**: pGP-AAV5-syn-FLEX-jGCaMP8f-WPRE (162379 Titre 1.97E13); AAV1.Syn.Flex.NES.jRGECO1a.WPRE.SV40 (100853 Titre 2.2E13)

For **Fig. 4:** AAV5-CAG-dLight1.1 (111067 Titre 1.8E13); pAAV5-hSyn-DIO-hM4D-mCherry (44362, Titre 2.1E13)

### Surgery

Rats were anaesthetised with 3% inhalant isoflurane gas with oxygen, delivered at a rate of 0.5 L per min throughout surgery. Anaesthetised rats were placed in a stereotaxic frame (Kopf), and an incision was made down the midline of the skull, and the scalp was retracted to expose the skull. A 1.0 *µ*L glass Hamilton syringe was lowered into the brain for viral infusions. For fibre photometry experiments, a fibre optic cannula (400 *µ*m, 6 mm, Doric) was then implanted above the injection site, and secured in place with dental cement, attached to the skull with 3 jeweller’s screws. Following surgery, rats were injected with a prophylactic (0.4 mL) dose of 300 mg/kg procaine penicillin. Rats were given a minimum of 3 weeks of recovery time following surgery to allow sufficient viral expression.

Surgical co-ordinates were pre-determined from pilot studies, with the pDMS targeted at the co-ordinates (mm from Bregma) A/P:-0.5, M/L:2.55, D/V:-4.8 with fibre optic placement targeted 0.1 mm dorsal to these injection sites. For data in Figure 2, the SNc was additionally targeted at co-ordinates A/P: -5.8, M/L: 1.5, D/V: -8.0 *±±*

### Apparatus

Training and recordings were conducted in high-top MED Associates operant boxes with a custom raised perspex roof that housed a camera, otherwise identical to those described previously ^13^, with the fan running continuously during recording. Liquid rewards for all experiments were 0.2 mL each of 20% sucrose solution (white sugar, Coles Australia) and 20% polycose solution (PolyJoule), which was flavoured with Tropical Punch Kool-Aid (0.225%). Pumps to deliver liquid rewards were located at least 30 cm beneath the base of the conditioning chambers, which were far enough away that animals could not hear the pump onset or offset. Pre-training in Fig. 2 was conducted with 45 mg grain pellets (BioServ).

### Fibre Photometry

Fibre photometry recordings were conducted using a dedicated fibre photometry rig, processor and software (RZ10X Processor, Synapse, Tucker-Davis Technologies, TDT), with modular ports for LEDs (465 nm and 560 nm excitation and 405 nm isosbestic), and photoreceivers, which interfaced with the rat via a Fluorescence Mini Cube (Doric). Patch cords used for recordings (400 *µ*m, Doric) were photobleached for a minimum of 2 h prior to first use. Light was measured at the tip of the patch cord prior to recording sessions and maintained at a minimum of 15 *µ*W. LEDs were modulated and demodulated via Synapse software at 331 Hz (465), 531 Hz (560) and 211 Hz (405) and low-pass filtered (6 Hz). MedPC signals were sent to Synapse, to indicate reward deliveries, magazine entries and lever presses, which were timestamped into the fibre photometry recordings.

### Behavioural Protocol and Food Restriction

#### Food restriction (all experiments)

Rats underwent 2–4 days of food restriction (10–20 g per rat per day) prior to the onset of magazine training and this continued throughout the experiment, with their weight monitored to ensure it remained above 90% of their pre-surgery body weight at all times. For at least 2 days prior to the onset of magazine training, rats were given 1– 2 h daily exposures to sucrose and polycose/kool-aid solution in their home cage.

#### Magazine training (all experiments)

Rats were given two days of magazine training prior to the onset of instrumental conditioning, which consisted of 20 deliveries each of polycose/kool-aid and sucrose solution, or 30 deliveries of grain pellets (Fig. 2) into the magazine, delivered intermingled (but non-overlapping) at random intervals averaging 60 s.

#### Instrumental training (Figs 1, 3 and 4)

Rats were trained using an alternating-lever paradigm, in which each lever was presented for up to 15 minutes or 15 outcomes, whichever came first, in alternating fashion, such that each lever was presented twice per session (total of 30 outcomes available per lever). On Day 1 of instrumental training, rats were trained to press both levers on a continuous reinforcement schedule, whereby every press was rewarded. This continued until rats reached the criterion of earning 30 of each reward in a single session, and was then repeated for another two days.

Over the following 3 days (Days 4-6 of instrumental training), rats were trained on a random ratio 2 (RR2) schedule, whereby presses were reinforced randomly with an average probability of 50%, on the same alternating-lever paradigm. Over the following 6 days (Days 7-12), rats were trained on the same paradigm under an RR5 schedule (presses reinforced on an average 20% probability).

#### Instrumental training (Fig. 2)

Rats were trained in the same alternating-lever protocol described above. For the first three days (pre-training), both levers delivered grain pellets under continuous reinforcement (Day 1-criterion), followed by two days on RR2. Rats were then trained for a further 6 days after daily DCZ injections for sucrose and polycose, delivered on an RR2 schedule.

#### Extinction (Figs 1 and 3)

Each lever was extinguished separately continuously for 15 min, with lever-presentation order counterbalanced within groups. There was a 1-min intertrial interval between each lever presentation.

#### Devaluation with Sensory Specific Satiety (Figs 2 and 4)

All rats received two 1-h pre-exposure sessions in their individual devaluation chambers prior to outcome devaluation testing. For each outcome devaluation test, rats were placed in their devaluation chamber for 50–60 min with ad libitum access to either Polycose/Kool-Aid or sucrose solution. The order of outcome presentation was counterbalanced between rats within each group and relative to hemisphere expressing the DREADD.

#### Outcome Devaluation Tests

Immediately following the devaluation period, rats were placed in the experimental chambers and underwent one of two extinction tests: (1) a 10-minute extinction test in which each lever was presented separately for 5 min, with lever presentation order counterbalanced relative to the devalued outcome and hemisphere expressing the DREADD (Fig. 2); or (2) a 5-minute choice extinction test in which both levers were presented simultaneously (Fig. 4). Each rat underwent the procedure twice, once following devaluation of each outcome.

### Histology and Immunofluorescence Staining

Within a week after the final test, the rats were perfused with 4% paraformaldehyde in phosphate buffer (PB), and their brains were sliced coronally at 40 *µ*m on a vibratome. At least six sections containing the pDMS, spanning +0.7 mm to *−*0.6 mm A/P from bregma were stained for dLight1.1, jRGECO1a and GCaMP. Sections were rinsed three times for 10 min each in 0.1 M phosphate buffered saline (PBS), then submerged in a blocking solution of PBS with 0.5% Triton and 10% normal horse serum (NHS) for 2 h at room temperature. Sections were then submerged in 400–600 *µ*L of primary antibody; rabbit anti-GFP (1:1000, Invitrogen) and/or chicken anti-mCherry (1:1000, Novus Biologicals), diluted in PBS with 0.2% Triton and 2% NHS for 48 h at 4 °C. Sections were then rinsed 3 times for 10 min in PBS, before being submerged in donkey-anti-rabbit Alexa 488 (1:1000, Invitrogen) and donkey-anti-chicken Alexa 546 (1:1000, Invitrogen), diluted in PBS with 0.2% Triton and 2% NHS for 2 h at room temperature. Sections were washed twice in PBS and twice in PB for 10 min each and mounted with Vectashield mounting medium (Vector Laboratories).

Placement of dLight1.1 injections and fibre cannulas were imaged 24–48 h later under a confocal microscope (BX16WI, Olympus) with 10*×* and 20*×* objectives using the boundaries defined by ^31^.

### Fibre Photometry Analysis

#### Fibre-photometry preprocessing

Fibre-photometry signals were acquired at 1,017 Hz and low-pass filtered at 6 Hz during acquisition. Demodulated signals were exported from Synapse and processed with custom Python scripts using Behapy (https://github.com/crnolan/behapy). Signals were down-sampled by a factor of 64 using zero-phase FIR decimation, yielding a sampling rate of 16 Hz. Recording intervals containing substantial artefacts were manually identified by a blinded observer and marked invalid using a validity mask. Excluded samples were linearly interpolated for processing and remained marked invalid for subsequent analyses.

For the default detrending method, the fluorescence signal was high-pass filtered at 0.05 Hz using a zero-phase, forward–backward FIR filter and divided by a smoothed version of the raw signal, obtained using a zero-phase, forward–backward FIR low-pass filter with a 1 Hz cutoff. This ratio was stored as the ΔF/F signal. For analysis, each signal was z-scored separately within each subject, session, task, run and recording site by subtracting its mean and dividing by its standard deviation.

#### Event-aligned and regression analyses

Lever presses were classified as ipsilateral or contralateral according to the recording hemisphere. Event times were mapped to the nearest photometry sample. For event-triggered analyses, signals were extracted from 2.5 s before to 2.5 s after each event. Samples marked invalid were excluded. Event-triggered signals were averaged across events within each rat and then across rats.

For event-related regression, a binary event stream was constructed for each behavioural event and expanded across time offsets from *−*2.5 s to just under +2.5 s to form a time-expanded design matrix. Predictors for all event types were fitted simultaneously to the z-scored ΔF/F signal using ordinary least squares, yielding a time-resolved coefficient for each event type. Invalid samples were excluded using the preprocessing mask. Predictor columns supported by 10 or fewer event occurrences were omitted. Regression coefficients were averaged by rat, event type and task for group-level summaries. Predictors included ipsilateral and contralateral lever presses; magazine entries not preceded by a press; rewarded and unrewarded magazine entries following ipsilateral or contralateral presses; and polycose and sucrose pump onsets.

For regressed and ΔF/F waveform analysis, we employed a bootstrap confidence-interval procedure (bCI). This approach allows for the direct comparison of waveform profiles for two groups of signals (e.g., IPSI vs CONTRA). For a given event category, signals were randomly resampled with replacement for the same number of trials in that category and the mean waveform was calculated. This was repeated 1000 times (i.e., 1000 bootstraps) to create a distribution of bootstrapped means. The differences between mean resampled waveforms (i.e. IPSI - CONTRA) were calculated at each time point, and 95% CIs were then calculated for each timepoint in the series (taking the 2.5 and 97.5 centiles from the ranked bootstrap distribution, expanded by √(n/(n – 1)) to correct for the narrowness bias). CIs that did not contain zero were identified, with at least three such consecutive time points constituting a significant difference (imposed to minimize the detection of spurious transients and corresponding to a consecutive threshold period of ∼0.19 s).

For event-related analysis, we used area under the curve (AUC) across a small temporal window to quantify signals specifically aligned to lever presses. For magazine entries, in which reward consumption can span a variable duration up to 2 seconds, peak analysis was used. The AUC (calculated via the trapezoidal method for integral calculation; trapz function in MATLAB) was calculated for each lever press using the same time window we had established in prior dLight analysis ^13^ ranging from 0.2 s before to 0.2 s after press. For analysis of dSPN calcium signals (GCaMP), we additionally used another two windows of the same duration, either 0.4 s before or 0.4 s after press. For magazine entries, the signal was extracted from 0 to 2 s after entry onset. For each pair of consecutive samples, the mean was calculated (a 125-ms moving window), and the peak was defined as the maximum (positive peak) or minimum (negative peak) of these windowed means, these windows were also established in our prior analysis ^13^.

### Video Analysis

Video footage was analysed from two behavioural sessions (the first and sixth sessions of RR5 training) within the experiment described in Fig. 4. Using custom recording software, video was captured on Luxonis PoE cameras (spatial resolution of 1280 *×* 800 pixels, nominal frame rate of 30 fps) that sent TTL streams to Synapse to indicate frame capture for synchronisation of video and MedPC data. Each device was centrally located above the conditioning chambers and recorded from two cameras that were offset to the left and right. Deeplabcut (version 3.0.0rc13)^32,33^ was used to infer the position of the neck (other points also obtained but not used) on all frames of each video. As in our previous work ^13^, the neck was found to be the most reliable midline estimate of upper body location.

For each frame, the x–y coordinates of the neck were retained if their likelihood measure was above 0.6 and retained coordinates were smoothed using a centred rolling median (six-frame window, 0.2 s) to reduce jitter. Speed (pixels/s) was calculated using Euclidean displacement over the time interval between successive frames. Tracking data from the left and right camera streams were extracted around left and right lever presses, respectively (i.e. left lever press data was only examined in the tracking data derived from the left camera). Left and right levers were categorised as either ipsi or contra, depending on the spatial relationship between the lever and the hemisphere expressing the hM4D DREADDs. For each press, the inferred x–y coordinates of the neck and the speed were extracted for the 1-s window leading up to the press and the 1-s window after the press.

For each lever in each session for each subject, average speed around the press was calculated. These average speed profiles were used to perform the cohort analysis. Specifically, the same bCI procedure used on the photometry data was conducted on the speed data, comparing ipsi vs, contra speed profiles within each session.

To analyse the consistency of lever press trajectories within subjects, we adapted a pairwise correlation approach in which correlations between all pairs of trajectories were averaged to provide a measure of movement consistency ^34^. Two windows were examined capturing position before (-0.5:0 s) and after (0:0.5 s) the press. Firstly, the x–y trajectory associated with each press was centred on their own spatial centroid (calculated as the mean x and y coordinates across the analysis period) to remove differences in absolute position while maintaining the shape of the trajectory. Then for every possible combination of pairs of press events within a lever type per session per subject, we assessed how similar the centred trajectories were. Specifically, for each pair of events, the centred x- and y-coordinates were multiplied at corresponding time points in the analysis and summed across the analysis window. At each time point, t, for events 1 and 2, we calculated: (x_1_ (t) *×* x_2_ (t)) + (y_1_ (t) *×* y_2_ (t)). A positive result indicates that the displacement from the centroid in both trials was broadly in the same direction, whereas negative results indicated displacement in opposing directions. The sum of these results was normalised by the magnitude of the two centred trajectories, resulting in a similarity coefficient ranging from –1 (opposing spatial pattern) to +1 (highly similar spatial pattern). Each coefficient was Fisher z-transformed and then averaged (transformed back to the – 1:+1 scale) to provide one consistency estimate for each lever, session and subject for each analysis window.

### Statistical Analysis

Unless otherwise specified, behavioural data were analysed using planned orthogonal contrasts which controlled the Type I error rate on a per-contrast basis at *α*=0.05. Where specified, planned, non-orthogonal contrast sets controlled the family-wise error rate at *α* =0.05 using the Bonferroni correction.

Across all experiments, planned contrasts were used to test training-related differences in AUCs and peaks. For session-based AUC and peak analyses, values were averaged within each recording site for each session, and each recording site was treated as an independent sample. Simple linear regression in Graphpad Prism was used to assess associations between individual-event AUCs and peak values across hemispheres, event types (press and entry), and sensors (dLight and jRGECO1a). For these event-level regressions, only subjects with bilateral recordings were included.

## Data Availability

All source data represented in the main figures are published in Figshare and are publicly available as of the date of publication.

Custom Python and MATLAB scripts are publicly available as of the date of publication.

Any additional information required to reanalyse the data reported in this paper is available from the lead contacts upon request.

## Author contributions

Conceptualization: GH, TJB, CN, JBG, BWB

Data collection: GH, TJB, EK

Analysis: GH, TJB, CN

Funding acquisition: BWB, GH, TJB

Writing: GH, TJB, JBG, CN, BWB

## Supplementary Figures

**Fig. S1.**
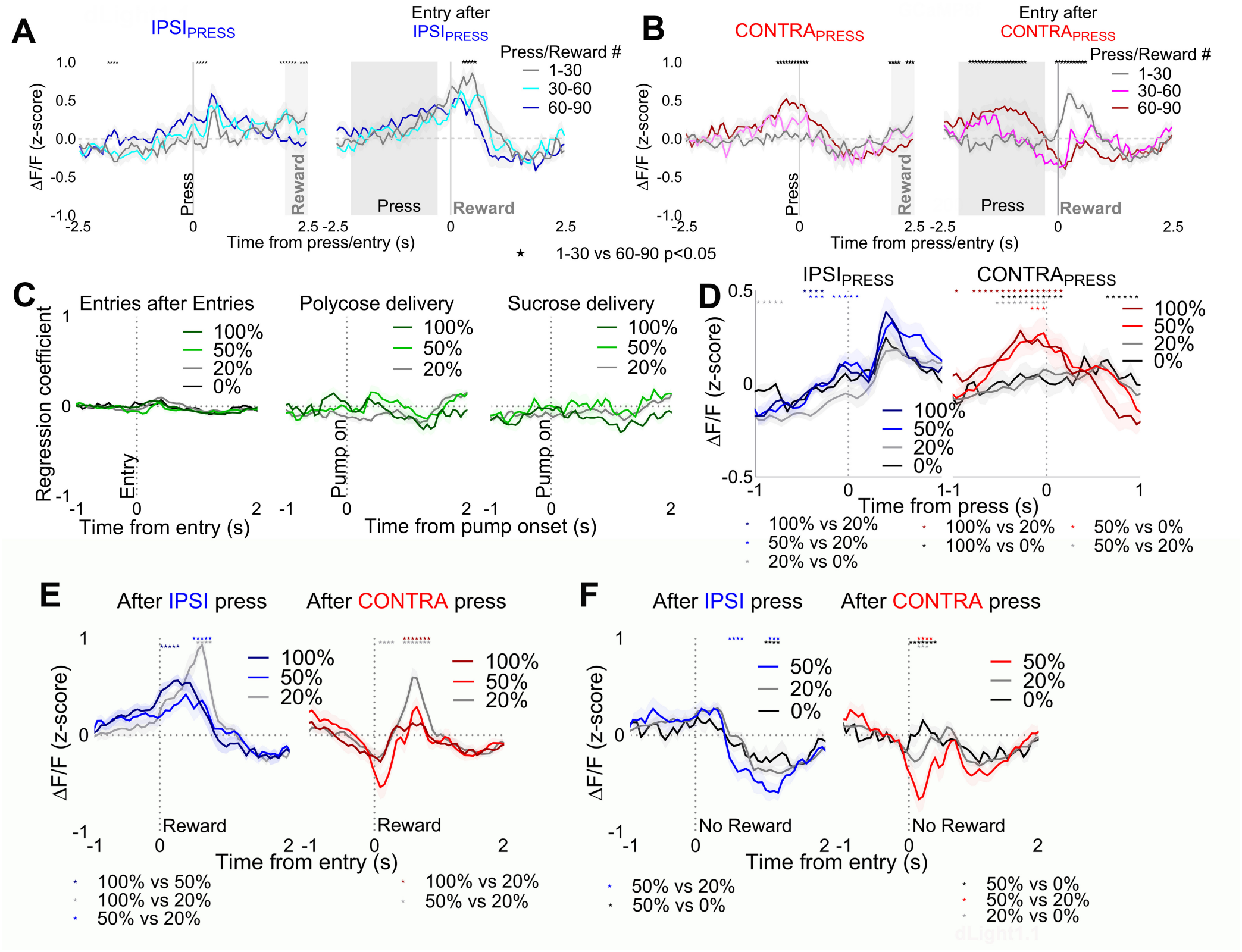
(**A**) Subject-averaged z-scored ΔF/F dopamine signals across blocks of 30 press-reward pairs during 100% reinforcement aligned to lever depression for ipsilateral presses (left) and the subsequent magazine entry (right), dotted line represents z=0, (**B**) As in **A** for contralateral lever presses (left) and subsequent rewarded entries (right). (**C**) Regressed dopamine signals averaged by recording site for each training schedule, aligned to magazine entries that didn’t follow a press (entries after entries, left), and aligned to pump onset for polycose (centre) and for sucrose (right) solution deliveries. (**D**) Subject-averaged z-scored ΔF/F dopamine signals averaged within each training schedule, aligned to lever depression for ipsilateral presses (left) contralateral presses (right). (**E**) Subject-averaged z-scored ΔF/F dopamine signals averaged within each training schedule, aligned to rewarded magazine entries following ipsilateral presses (left) contralateral presses (right). (**F**) As in E, for nonrewarded magazine entries. For all panels stars indicate significant differences between waveforms (95% bCI).

**Fig. S2.**
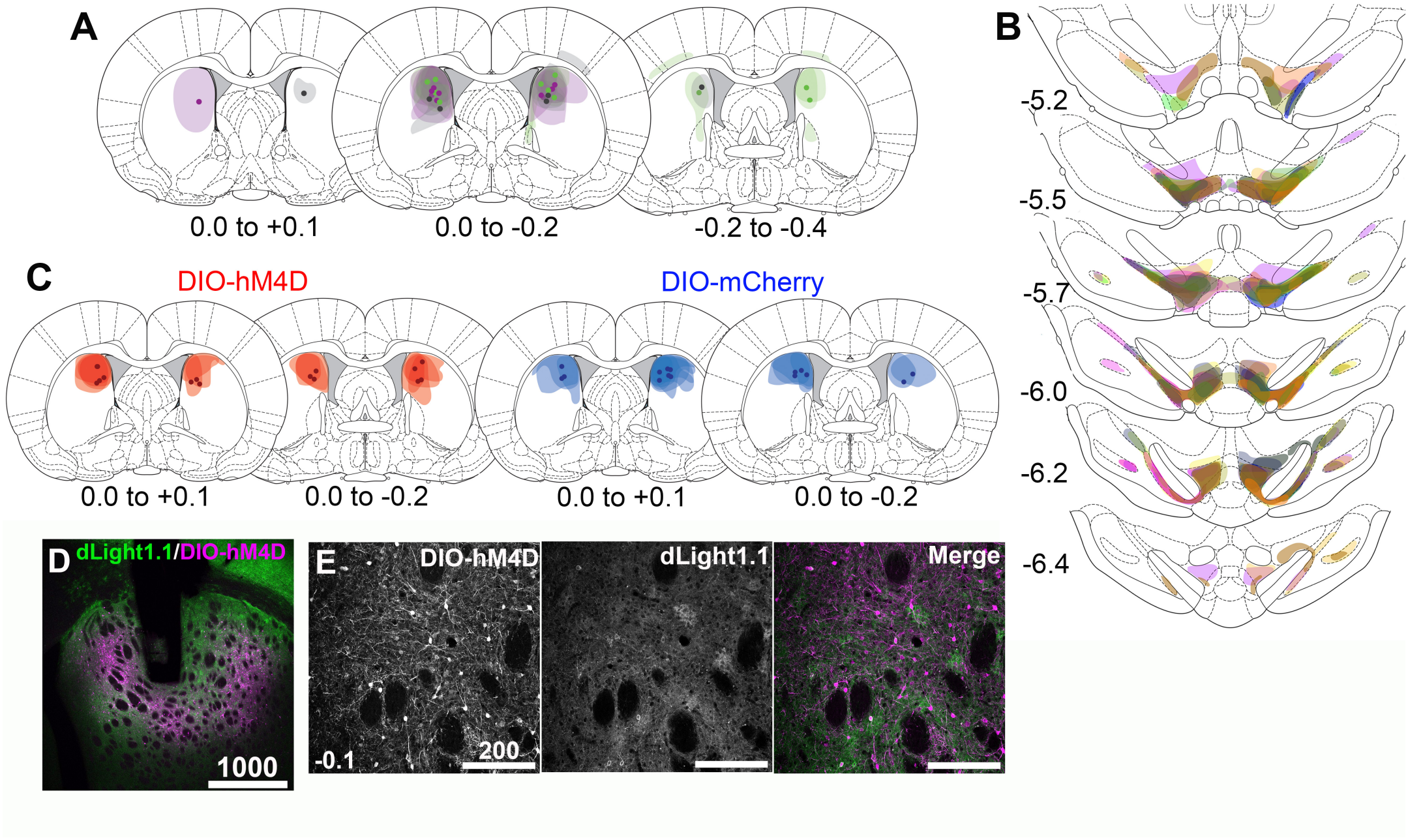
(**A**) Spread of biosensor and location of fibre photometry cannula tip for all recording experiments, represented on a coronal plane. Purple: fibre photometry cannula tip (dot) and dLight expression around cannula tip (shaded) for data in Figs 1 & S1. Green: fibre photometry tip (dot) and GCaMP expression (shaded) for data in Figs 3 & S3. Black: Fibre photometry tip (dot) and area of overlap between jRGECO1a and dLight (shaded) for data in Figs 3 & S3. Numbers below each slice represent the distance (mm) from bregma. (**B**) Location and spread of the DIO-hM4D in all TH-Cre rats in Fig 2, represented on a coronal plane. Each colour indicates one rat. Numbers to the right indicate distance (mm) from bregma. (**C**) Location and spread of fibre photometry cannula tips (dots), DIO-hM4D (left, red) and DIO-mCherry (right, blue) at its widest point for each rat in Figs 4 & S4. Numbers below coronal planes indicate distance (mm) from bregma. (**D**) Location of fibre photometry cannula and spread of dLight (green) and DIO-hM4D (purple) in the pDMS (-0.1mm from bregma) for one example rat. (**E**) Higher resolution image from (D) showing co-expression of DIO-hM4D and dLight.

**Fig. S3.**
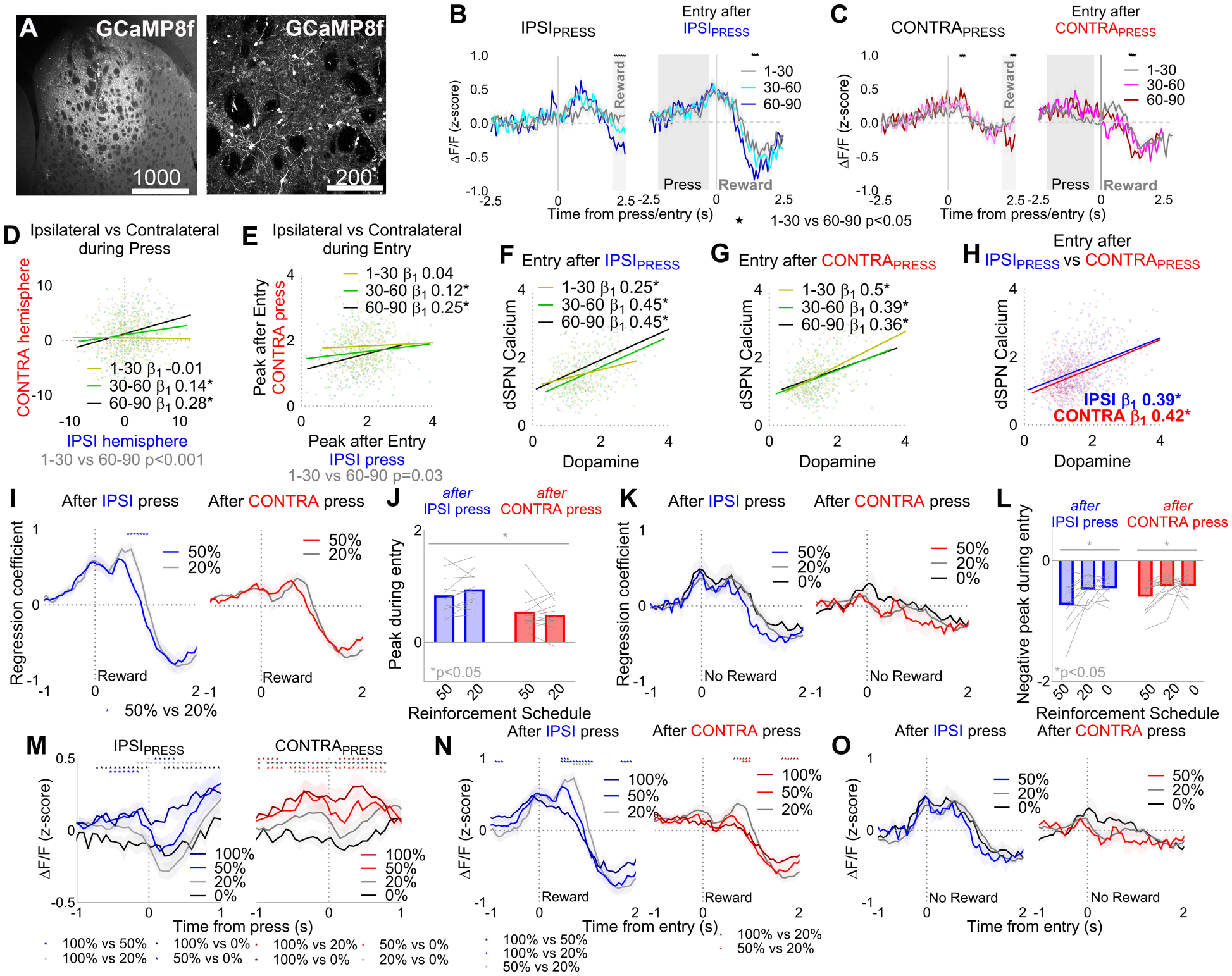
(**A**) Left: Cannula-tip location and DIO-GCaMP spread in one representative rat. Right: Higher-resolution view of dSPN GCaMP expression in the same slice. (**B**) Subject-averaged z-scored ΔF/F calcium signals across successive blocks of 30 press–reward pairs during 100% reinforcement, aligned to lever depression for ipsilateral presses (left) and subsequent magazine entry (right). Shading marks the window containing 90% of presses or rewarded entries. (**C**) As in **B** for contralateral presses and rewarded entries. (**D**) AUC of lever-press-aligned z-scored ΔF/F GCaMP signals recorded simultaneously in the ipsilateral and contralateral hemispheres of bilaterally recorded rats, within successive blocks of 30 press–reward pairs. Each dot represents one press; lines show simple linear regression fits. (**E**) As in **D** for peak ΔF/F following rewarded magazine entries. (**F–G**) Peak z-scored ΔF/F dopamine and calcium signals for each rewarded magazine entry following ipsilateral (**F**) or contralateral (**G**) presses, within successive blocks of 30 press–reward pairs. Lines show simple linear regression fits. (**H**) As in **F–G** for all 90 rewarded entries following ipsilateral and contralateral presses. (**I**) Mean regressed GCaMP signals across recording sites during rewarded magazine entries following ipsilateral (left) or contralateral (right) presses, under 50% and 20% reinforcement schedules, x-axis represents time from entry (s). Stars indicate significant waveform differences (95% bCI). (**J**) Mean peak regressed dopamine signal at each recording site during rewarded magazine entries following an IPSI or CONTRA press; bars represent the mean. (**K**) As in **I** for nonrewarded magazine entries. (**L**) Mean negative peak regressed dopamine signal at each recording site during nonrewarded magazine entries; bars represent the mean. (**M**) Subject-averaged z-scored ΔF/F GCaMP signals by training schedule, aligned to lever depression for ipsilateral (left) and contralateral (right) presses. Stars indicate significant waveform differences (95% bCI). (**N**) As in M, aligned to rewarded magazine entries following ipsilateral (left) or contralateral (right) presses. (**O**) As in **N** for nonrewarded magazine entries.

**Fig. S4.**
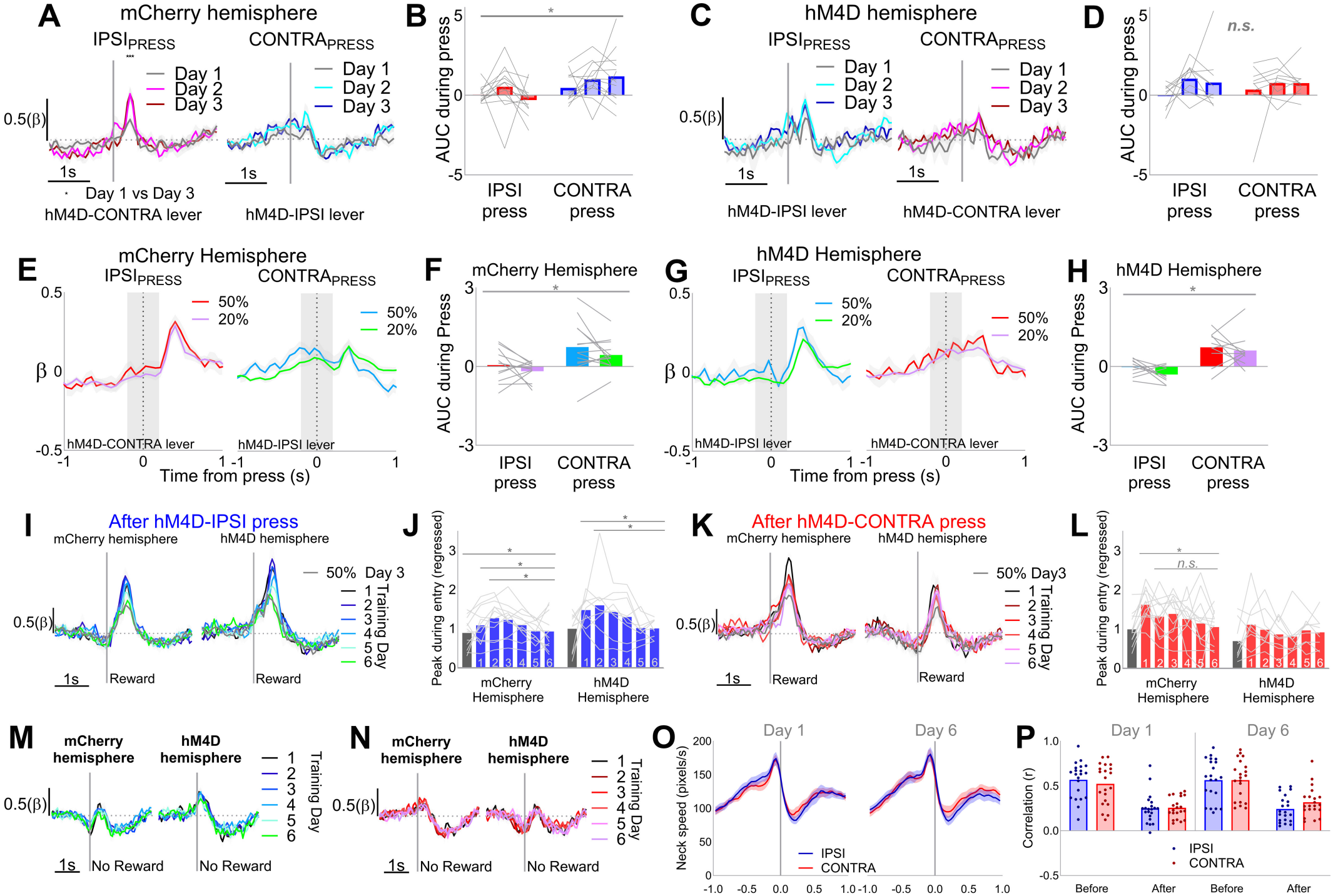
(**A**) Subject-averaged regressed dopamine signals across each day of 100% training in the intact hemisphere. Signals are aligned to lever depression when animals make an ipsilateral (left) and contralateral (right) lever press. Dotted line represents *β*=0, stars indicate significant differences between waveforms (95% bCI). (**B**) AUC of the regressed dopamine signal in the intact hemisphere for each subject across each day of 100% training (left to right) during ipsilateral (left, red) and contralateral (right, blue) presses. Bars indicate means. (**C**) As in **A** for the inhibited (hM4D) hemisphere. (**D**) As in **B** for the inhibited (hM4D) hemisphere. (**E**) Subject-averaged regressed dopamine signals in the intact (mCherry) hemisphere during ipsilateral (left) and contralateral (right) lever presses across 50% and 20% reinforcement training, shading indicates AUC window. (**F**) AUC of the regressed dopamine signal in **E** for each subject, bars indicate means. (**G-H**) Same and **E-F** for the hM4D-inhibited hemisphere. (**I**) Subject-averaged regressed dopamine signals for each day of 20% training and the final day of 50% training in the intact hemisphere (left) and the hM4D-inhibited hemisphere (right), aligned to magazine entry after an hM4D-IPSI press. (**J**) Peak of the regressed dopamine signals in **I** for each subject in the intact hemisphere (left) and the hM4D-inhibited hemisphere (right). Bars indicate means. (**K**) same as **I** for rewarded entries that followed an hM4D-CONTRA press. (**L**) same as **J** for rewarded entries that followed hM4D-CONTRA press. (**M**) Subject-averaged regressed dopamine signals aligned to magazine entry for unrewarded entries that followed an hM4D-IPSI press in the intact hemisphere (left) and the hM4D-inhibited hemisphere (right) across each day of 20% training. (**N**) As in **M** for unrewarded entries that followed an hM4D-CONTRA press. (**O**) Subject-averaged speed of movement of the neck (pixels/s) over the 1-second pre-press and post-press epochs for IPSI and CONTRA lever presses averaged across Day 1 (left) and Day 6 (right) of 20% training. (**P**) Subject-averaged correlation in the x-y position of the neck for all presses on the IPSI and CONTRA levers across the pre-press (before, left bars) and post-press (after, right bars) epochs for Day 1 (left panel) and day 6 (right panel) of 20% reward training.

